# Beyond Visual Diagnosis: A Knowledge-Grounded Multimodal Framework for Multi-Crop Disease Diagnosis and Advisory

**DOI:** 10.64898/2026.12.17.775039

**Authors:** Hafiz Umer Draz, Tooba Pervaiz, Abeer Aljohani

**Author notes:** Contributing authors. These authors contributed equally to this work (Hafiz Umer Draz, Tooba Pervaiz).

## Abstract

Crop diseases cause major yield losses, and smallholder farmers in South Asia rarely get a timely diagnosis. Most existing AI tools only recognize a disease from an image. They cover a few crops and give limited guidance on what the farmer should do next. This paper presents a knowledge-grounded multimodal framework for multi-crop plant disease diagnosis. A single-class YOLO26s detector finds the diseased region, an imbalance-aware ViT-Base model classifies it, and a knowledge base supplies matching agronomic guidance. A language model then turns this evidence into an answer in English or Urdu. The classifier was trained on 123,588 images covering 91 disease classes across 14 crops, using capped inverse-frequency class weights and focal loss. It reached 95.10% test accuracy and 92.64% macro-F1. The detector was trained on 14 merged crop datasets and obtained a mAP@50 score of 69.12% on the held-out images. The knowledge base contains a collection of 291 entries on crop diseases. The hybrid retrieval method using dense E5 embeddings with BM25 and cross-encoder reranking obtained a Hit@10 of 0.985 and a Hit@1 of 0.824. The results indicate that the detection, classification, retrieval, and English and Urdu response generation processes can be unified into a single system. The framework provides a practical ground for disease advisory in South Asian agriculture.

## 1 Introduction

The agriculture sector plays a vital role in the world food system, and crop disease is among the most persistent threats to it. The FAO (Food and Agriculture Organization) reports that up to 40% of global crop production is lost each year to plant pests and diseases. This results in economic losses of more than USD 220 billion [1]. A handful of cereal crops, namely wheat, rice, and maize, already supply nearly half of humanity’s calories. The burden is not shared evenly. It is heaviest in smallholder economies, and South Asia is among the most exposed regions. Smallholder farms make up more than 70% of all farms in South Asia and cultivate about half of its cropped area [2]. Agriculture also remains a major economic pillar, even though its share of GDP (Gross Domestic Product) has declined. The regional sector is valued at more than USD 700 billion [3]. Single epidemics show how costly disease can be. During the last epidemic in the 1990s, Cotton Leaf Curl Virus is known to have caused an estimated loss of USD 5 billion to one economy in South Asia [4]. Climate shocks like devastating floods in the region have also systematically destroyed billions of dollars’ worth of standing crops in one season. Disease detection is still predominantly done by visual assessment, guesswork or late referral. Once a diagnosis is given to a farmer, containment options have typically been limited.

The identification of plant diseases using computer vision has gone through several stages. The initial investigations were conducted using traditional machine learning methods, with handmade features representing visual properties like color, texture, and shape [5]. The use of deep convolutional neural networks (CNNs) enhanced the feature extraction and classification results, and in some studies, the accuracy was more than 90% for controlled datasets using individual crops [6]. These ideas were developed further in subsequent research, which progressed from image classification to object detection to locate and identify disease symptoms in images. In more recent developments, transformer-based architectures have been added to enhance the localization of lesions especially in complex field conditions (variations in light, background, and leaf orientation).

Recent studies have also explored the integration of large language models (LLMs) and vision-language models (VLMs) with computer vision systems. These strategies introduce new elements such as natural language interaction, disease-related explanations, and knowledge retrieval to go beyond classification and detection of disease. For example, AgriDoctor [7] integrates image analysis, knowledge retrieval and language-based interaction to deliver much more complete diagnostic assistance.

Although significant progress has been made, current plant disease diagnosis systems are limited in multi-crop coverage, class imbalance, and regional applicability. A great number of approaches are tested on limited diversity of crops and diseases [6, 8], and biased class distributions can result in sub-optimal recognition of less common disease categories [9]. Moreover, the issues of language accessibility and regional agricultural knowledge are not adequately covered [10, 11]. For example, AgriDoctor [7] is designed to facilitate Chinese and English communication, and its knowledge base is not directly geared towards the South Asian agricultural advisory system. The constraints underscore the need for integrated methods that are reliant on the ability to diagnose the disease and provide accessible, regionally-relevant agricultural information.

This study suggests an integration framework for multi-crop disease classification, disease detection, and retrieval-augmented agricultural knowledge support. It investigates class imbalance in disease classification, and introduces a unified multi-crop detection dataset for disease localization. Further, a RAG based component has been introduced to give regional agricultural knowledge through English and Urdu interaction.

The major contributions from this study are:

- We present a multi-crop disease recognition pipeline for 14 crops. It pairs a YOLO26s detector, trained on a unified dataset merged from public sources, with an imbalance-aware ViT-Base classifier covering 91 disease classes.
- We curate a structured South Asian knowledge base of 291 crop disease entries, covering disease characteristics, symptoms, transmission, control, and differential diagnosis.
- We integrate visual predictions with hybrid retrieval-augmented generation to give evidence-based recommendations, accepting queries and returning answers in English and Urdu.

## 2 Related Work

The most popular methods used for crop disease recognition using leaf images are convolutional and transformer based classifiers. On leaf disease data with a large number of categories, Sufi et al. [12] benchmarked ResNet-50 against a hybrid ResNet+ViT model. The pure CNN was marginally ahead (98.74% vs. 98.58% accuracy). This suggests that attention-based fusion does not automatically beat strong convolutional baselines at this scale. Ullah et al. [13] proposed DeepPlantNet, a 28-layer lightweight CNN with fire modules and mixed filter sizes. It reached 98.49% accuracy on an eight class scheme and 99.85% on three class scheme. In 2026, a benchmarking study was published [14], introducing the two small CNNs known as PlantaNet and PlantaNetLite. They were compared with eight pretrained tiny vision transformers on a 51-class dataset of almost 45,000 images from multiple crops. PlantaNet reached 99.66% test accuracy and was an order of magnitude smaller than the transformer baselines.

Another 2026 study [15] used a 14-crop, 38 class dataset to build V^2^PlantNet, a modified MobileNet with only 389K parameters. It reached 98% test accuracy, which shows that multi-crop classification does not strictly need large architectures. A hybrid ResViT-152 model [16] targeted three crops jointly (corn, tomato, potato). It reported per crop accuracy of about 99% in intra-dataset evaluation and 95% to 96% in cross-dataset evaluation. A narrower crop scope therefore tends to give a higher accuracy ceiling than the 14 crop, 91 class setting used in this work.

YOLO variants dominate real-time lesion and region detection for crop disease. On a four-species dataset (grape, bell pepper, corn, potato), YOLO-LeafNet [17] improved on a YOLOv8 baseline. This shows that multi-species detection can approach saturation on curated, well-lit datasets. Results drop sharply once field conditions and dataset diversity increase. YOLOv8-GSC [18] achieved only 77.6% and 74.0% mAP50 on the two datasets, PlantVillage and Agriculture-Vision, respectively. Yet, it was an improvement over eight previous detectors, built specifically for the job. YOLOv11-MPD [19] focused on multipart maize disease in a complex field environment and achieved only 79.5% mAP50. Single-crop detectors work well on more constrained problems. SRC-YOLOv8n [20] achieved mAP50 of 96.1% on apple leaf disease with a parameter reduction of more than 16%. Moreover, an existing YOLOv7 model for tea leaf disease, YOLO-T [21], achieved an mAP of 98.2%.

The most similar architecture has been proposed to the pipeline is AgriDoctor [7]. It integrates a CLIP-based classifier, a YOLOv12 detector, a FAISS knowledge retriever, and an LLM fusion layer. It is developed based on the benchmark of AgriMM, which contains 400,000 images in 29 crops and 138 disease types, 831 bilingual English and Chinese knowledge points, and 300,000 bilingual routing prompts. AgriDoctor achieves 96.2% classification accuracy, 89.3% mAP@50 for detection, and 0.9765 semantic-consistency score on knowledge-grounded question answering. A single-crop analog is RAG-augmented YOLOv8 for coffee disease detection [22] which is narrower. It is combined with a YOLOv8n detector and a RAG-LLM pipeline.

On real field imagery from the BRACOL dataset it reaches only 68.1% mAP@0.5. This is just a reminder that RAG grounding does not enhance the accuracy of the vision model.

On the retrieval side, an adaptive hybrid retrieval framework (AHR-RAG) [23] constructed a knowledge triplet base of 916,239 entries with five crops (wheat, rice, corn, potato, cotton). It reported 0.896 QA accuracy by combining BM25 sparse retrieval with semantic and multi-hop retrieval. Wu et al. [24] took a graph-augmented approach called Crop GraphRAG. It retrieves entity subgraphs alongside passages to reduce hallucination in pest and disease question answering. It outperformed RAG only baselines in the authors’ own comparison and ablation experiments.

Prior Pakistan focused work has addressed language accessibility, largely without deep-learning-based visual diagnosis. An intelligent mobile app for crop disease diagnosis in Pakistan [25] utilized a fuzzy inference system rather than a trained classifier. It reached up to 99% accuracy on a pool of 100 real crop problems for wheat and cotton. Urdu interaction was layered on top of rule-based reasoning. Similarly, the IoAT-enabled “Kistan Pakistan” prototype [26] offered a bilingual Urdu and English interface for smart-farming advisories. These advisories were driven by IoT sensor data (soil moisture, pH, temperature) and not by image-based disease detection. Neither system has a trained vision model, a disease-specific knowledge base, or retrieval-augmented generation. This is the gap that the RAG-grounded, vision-based pipeline of this work, with English and Urdu query and response support, is meant to close.

Table 1 places the classification, detection, and RAG components of this work against the reviewed literature. The metrics are not directly comparable across tasks, because accuracy, mAP, and QA accuracy measure different things. The table should therefore be read together with the discussion above and not as a ranked list. Most of the systems in the table cover one part of the task, such as image-based diagnosis or question answering. AgriDoctor [7] is the closest, combining classification, detection, and retrieval in one system, with support for English and Chinese. This work follows a similar pipeline, with a focus on 14 crops, class imbalance, and a South Asian knowledge base that can be queried and answered in English and Urdu.

**Table 1.**
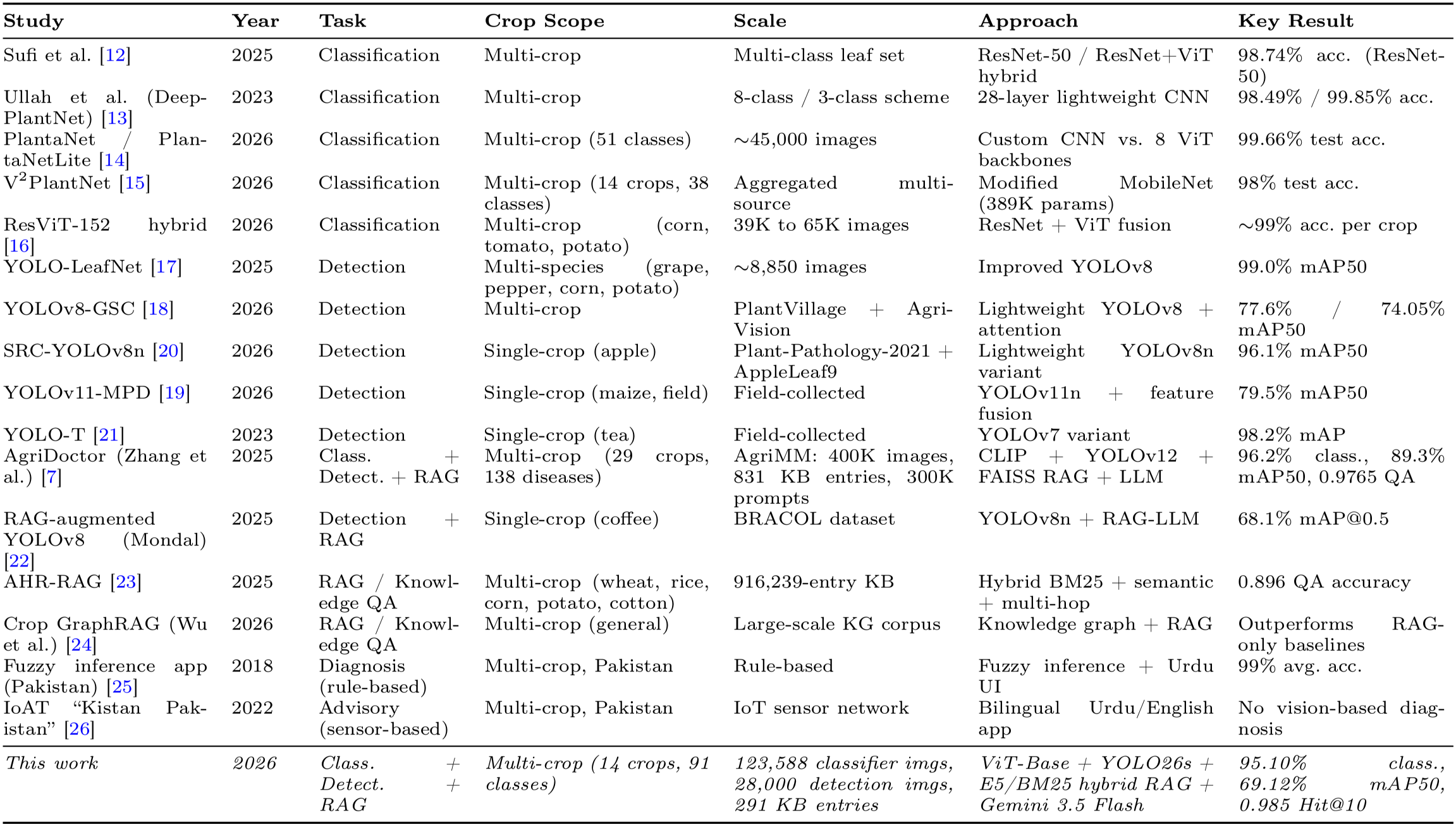
State-of-the-art comparison across classification, detection, and RAG-based diagnosis systems.

| **Study** | **Year** | **Task** | **Crop Scope** | **Scale** | **Approach** | **Key Result** |
|---|---|---|---|---|---|---|
| Sufi et al. [12] | 2025 | Classification | Multi-crop | Multi-class leaf set | ResNet-50 / ResNet+ViT hybrid | 98.74% acc. (ResNet-50) |
| Ullah et al. (Deep-PlantNet) [13] | 2023 | Classification | Multi-crop | 8-class / 3-class scheme | 28-layer lightweight CNN | 98.49% / 99.85% acc. |
| PlantaNet / Plan-taNetLite [14] | 2026 | Classification | Multi-crop (51 classes) | ∼45,000 images | Custom CNN vs. 8 ViT backbones | 99.66% test acc. |
| V<sup>2</sup>PlantNet [15] | 2026 | Classification | Multi-crop (14 crops, 38 classes) | Aggregated multi-source | Modified MobileNet (389K params) | 98% test acc. |
| ResViT-152 hybrid [16] | 2026 | Classification | Multi-crop (corn, tomato, potato) | 39K to 65K images | ResNet + ViT fusion | ∼99% acc. per crop |
| YOLO-LeafNet [17] | 2025 | Detection | Multi-species (grape, pepper, corn, potato) | ∼8,850 images | Improved YOLOv8 | 99.0% mAP50 |
| YOLOv8-GSC [18] | 2026 | Detection | Multi-crop | PlantVillage + Agri-Vision | Lightweight YOLOv8 + attention | 77.6% / 74.05% mAP50 |
| SRC-YOLOv8n [20] | 2026 | Detection | Single-crop (apple) | Plant-Pathology-2021 + AppleLeaf9 | Lightweight YOLOv8n variant | 96.1% mAP50 |
| YOLOv11-MPD [19] | 2026 | Detection | Single-crop (maize, field) | Field-collected | YOLOv11n + feature fusion | 79.5% mAP50 |
| YOLO-T [21] | 2023 | Detection | Single-crop (tea) | Field-collected | YOLOv7 variant | 98.2% mAP |
| AgriDoctor (Zhang et al.) [7] | 2025 | Class. + Detect. + RAG | Multi-crop (29 crops, 138 diseases) | AgriMM: 400K images, 831 KB entries, 300K prompts | CLIP + YOLOv12 + FAISS RAG + LLM | 96.2% class., 89.3% mAP50, 0.9765 QA |
| RAG-augmented YOLOv8 (Mondal) [22] | 2025 | Detection + RAG | Single-crop (coffee) | BRACOL dataset | YOLOv8n + RAG-LLM | 68.1% mAP@0.5 |
| AHR-RAG [23] | 2025 | RAG / Knowl-edge QA | Multi-crop (wheat, rice, corn, potato, cotton) | 916,239-entry KB | Hybrid BM25 + semantic + multi-hop | 0.896 QA accuracy |
| Crop GraphRAG (Wu et al.) [24] | 2026 | RAG / Knowl-edge QA | Multi-crop (general) | Large-scale KG corpus | Knowledge graph + RAG | Outperforms RAG-only baselines |
| Fuzzy inference app (Pakistan) [25] | 2018 | Diagnosis (rule-based) | Multi-crop, Pakistan | Rule-based | Fuzzy inference + Urdu UI | 99% avg. acc. |
| IoAT “Kistan Pak-istan” [26] | 2022 | Advisory (sensor-based) | Multi-crop, Pakistan | IoT sensor network | Bilingual Urdu/English app | No vision-based diag-nosis |
| *This work* | *2026* | *Class. + Detect. + RAG* | *Multi-crop (14 crops, 91 classes)* | *123,588 classifier imgs, 28,000 detection imgs, 291 KB entries* | *ViT-Base + YOLO26s + E5/BM25 hybrid RAG + Gemini 3.5 Flash* | *95.10% class., 69.12% mAP50, 0.985 Hit@10* |

**Table 2.** Dataset composition by component.

| Component | Classes | Images | Split |
|---|---|---|---|
| Classifier (Bangladesh Multi-Crop) | 91 | 123,588; 12,414 held-out test | Train / Validation / Test |
| Detector (merged ) | 1 (“dis-eased”) | 27,606 processed; 28,000 / 4,085 / 4,085 after preparation | 70 / 15 / 15 per crop |

**Table 3.** Per-crop image counts for the detection dataset.

| Crop | Images | Crop | Images |
|---|---|---|---|
| Banana | 1,986 | Papaya | 2,000 |
| Cauliflower | 1,690 | Potato | 1,939 |
| Corn | 1,997 | Rice | 1,995 |
| Cotton | 2,000 | Sugarcane | 1,938 |
| Guava | 1,936 | Tea | 1,887 |
| Jute | 1,916 | Tomato | 2,000 |
| Mango | 1,999 | Wheat | 1,993 |

## 3 Methodology

The framework is one continuous pipeline. Two datasets feed two complementary visual models. Their output selects the knowledge that a bilingual retrieval layer and a language model turn into a farmer-facing answer. Two datasets were built because classification and detection need different supervision. An image-level labeled set trains ViT-Base, and a box-annotated set trains YOLO26s. The classification dataset [27] contains 123,588 images across 94 labeled classes spanning 14 crops. Label names were normalized and duplicate healthy categories were merged, which reduced 94 classes to 91. The dataset is substantially imbalanced, so capped inverse-frequency class weighting was combined with focal loss. For class *c*, with *N*_*c*_ training samples out of *N* total samples, the class weight is:

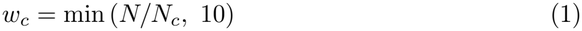

For a sample with true-class probability *p*_*t*_, focal loss is:

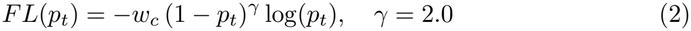

Class weighting raises the contribution of minority classes, and focal loss puts more weight on hard examples. The dataset was then split into training, validation, and held-out test subsets. A separate detection dataset was needed because the classification data has no spatial annotations. Fourteen crop-specific detection datasets were collected from Roboflow Universe and supplemented with additional plant disease images obtained through web scraping from publicly accessible online sources. These images were merged into a common format, and disease-specific annotations were collapsed into one generic “diseased” class instead of 91 separate categories. YOLO26s therefore performs localization only, while ViT-Base performs fine-grained classification. Detection data was capped at roughly 2,000 images per crop so that large source datasets would not dominate training. Each crop’s data was split 70/15/15 into train, validation, and test sets before augmentation. This way, augmented variants of a source image never cross partitions. Crops below the 2,000-image target received horizontal-flip and brightness augmentation on the training split only. Validation and test images were left unaugmented. The two datasets are complementary. The classification data teaches ViT-Base 91-way disease discrimination, and the detection data[28] teaches YOLO26s spatial localization..

The visual pipeline pairs two models. ViT-Base handles 91-class disease classification, and YOLO26s handles diseased-region localization. YOLO26s first isolates the relevant region, and ViT-Base then classifies it. ViT-Base has about 86M parameters, with 12 encoder layers, 12 attention heads, and a hidden size of 768. It splits each image into fixed 16 × 16 patches and projects every flattened patch into a 768-dimensional embedding. A learnable CLS token and positional embeddings are added to form the input sequence *z*_0_:

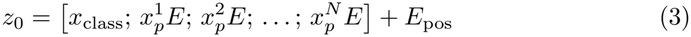

The sequence passes through 12 Transformer encoder blocks. Each block uses multi-head self-attention and feed-forward layers with residual connections and layer normalization:

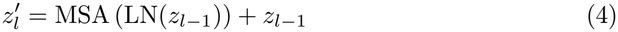

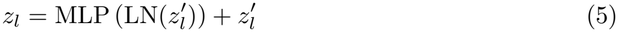

The attention operation is:

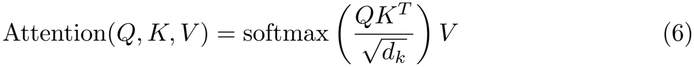

where *Q, K*, and *V* are the query, key, and value projections. The final CLS representation goes through a linear classification head and a softmax:

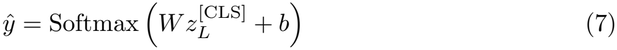

where *W* ∈ ℝ^768*×*91^, *b* ∈ ℝ^91^, and *ŷ* is the predicted probability distribution over the 91 classes.

### Algorithm 1

ViT-Base Training for Crop Disease Classification

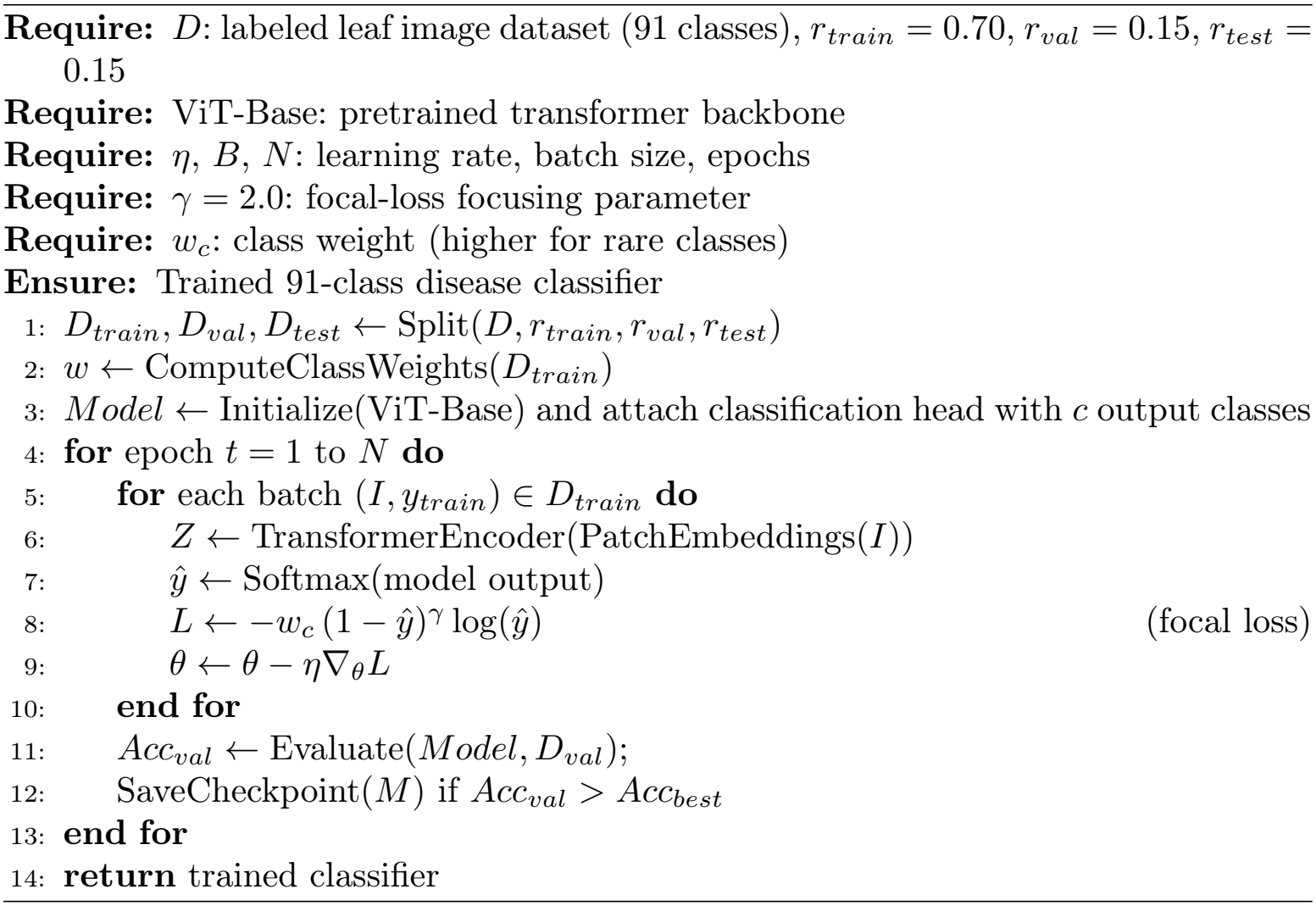

YOLO26s has about 9.5M parameters. With the full image, it can forecast which areas of the image are likely to be affected by a disease and assign a confidence score to each area. We retain the best detected result, crop out the original image with a small margin and send the cropped image to ViT-Base. The detector is only looking for the diseased area. The disease is determined by the classifier.

Intersection over Union between a predicted box and its ground truth is used to measure localization quality:

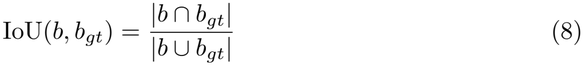

### Algorithm 2

YOLO26s Training for Diseased Region Localization

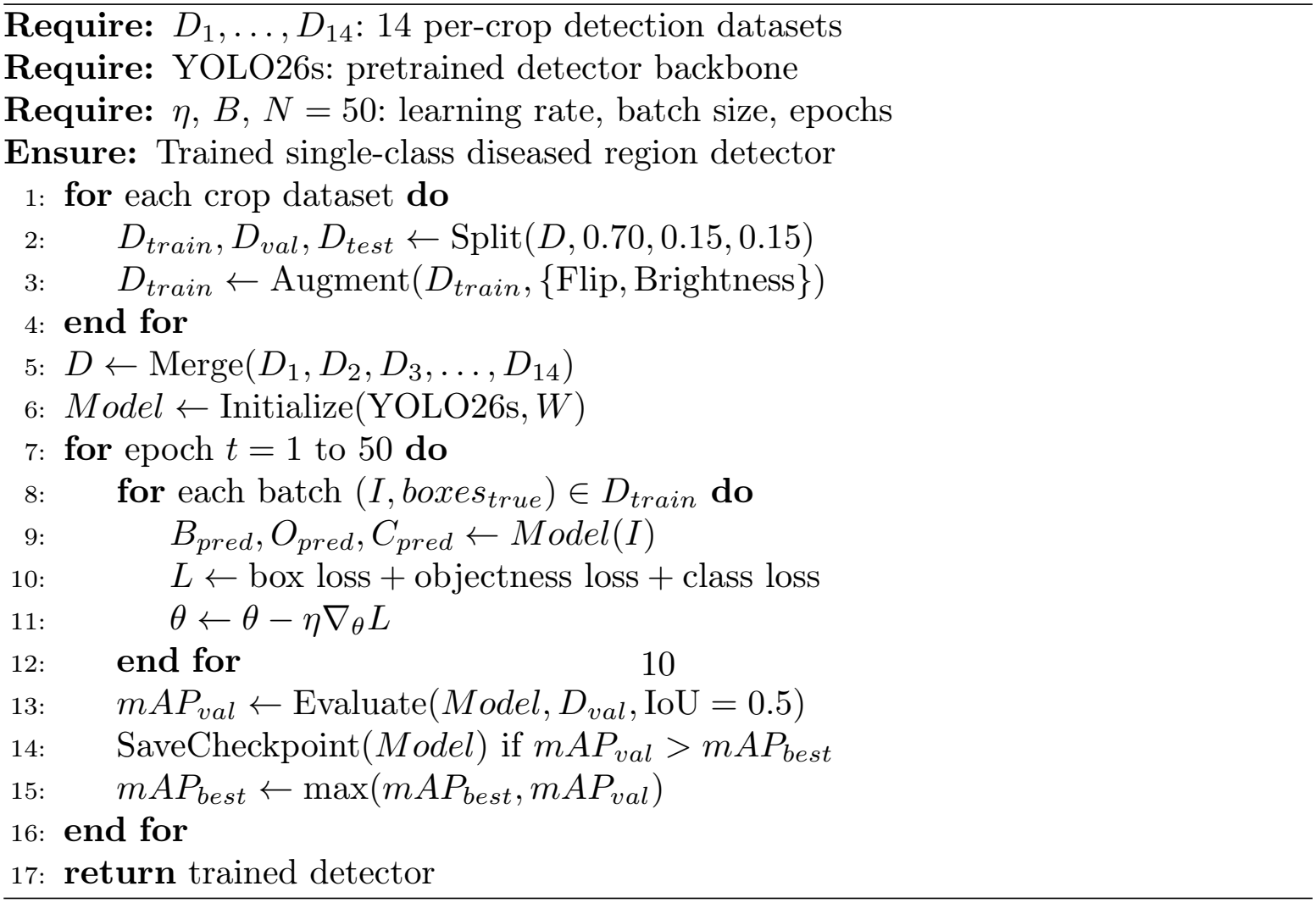

At inference, the YOLO26s localize the most relevant diseased region first. ViT-Base is then used to classify the cropped region for all 91 classes, and the highest score class is used for knowledge retrieval. If YOLO26s does not confidently detect anything, the pipeline does not fail, but it will skip the task of cropping the image and instead process and classify the entire image. Separating the two steps allows only YOLO26s to be a reliable single-class region proposer. ViT-Base is trained to tackle the more challenging 91 way classification task. The ViT prediction provides the disease identification to be retrieved and localization is provided by the YOLO bounding box for visualization. The visual pipeline is followed by a retrieval augmented generation (RAG) layer that anchors answers to structured agronomic knowledge, rather than relying on a language model’s memory. It includes information on disease background, symptoms, transmission, control, South Asian context, and differential. The knowledge base is a structured CSV file written in English. Each row is a crop disease entry with fields for Introduction, Symptoms, Transmission, Control, South Asia Context, and Differential Diagnosis, plus crop, label, and verification metadata. The populated fields of each entry are concatenated into one text, so retrieval keeps the relationship between the different types of information. Dense retrieval uses multilingual E5-small, which has about 118M parameters, 12 layers, and 384-dimensional embeddings. It matches English and Urdu queries to the English entries directly, with no translation step. Given a knowledge entry *t* and query *q*:

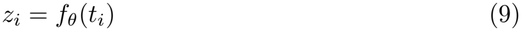

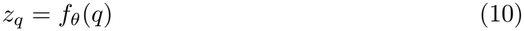

Both vectors are L2-normalized, so similarity can be written as cosine similarity:

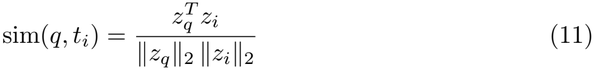

The normalized embeddings are indexed with FAISS IndexFlatIP. This small E5 model was chosen for practical, memory constrained deployment. BM25 adds a complementary lexical signal for explicit disease, crop, symptom, and pathogen terms. The two rankings are fused with Reciprocal Rank Fusion:

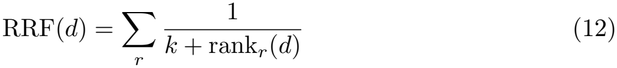

where *r* indexes each retrieval ranking and *k* = 60. This avoids the need for FAISS and BM25 scores to be directly comparable. The fused candidates are then reranked with a MiniLM-L6 cross-encoder of about 22.7M parameters and 6 layers. For query *q* and candidate *t*_*i*_, the relevance score is:

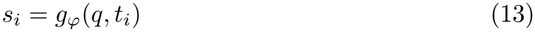

Candidates are ordered by *s*_*i*_ and the highest-ranked entries become the final context. When a query names a crop from a predefined English and Urdu crop vocabulary, results are filtered deterministically to that crop’s metadata:

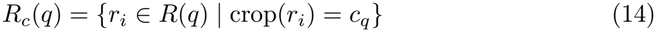

This filtering complements semantic retrieval and does not replace it. When no crop is detected, the general hybrid pathway is kept. For crop specific queries, an expanded pool of 3,000 candidates is retrieved before crop filtering narrows it to the top-*K* entries. For an image *x*, YOLO26s locates a region *b*, which is passed to ViT-Base:

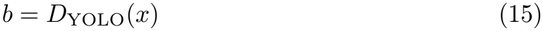

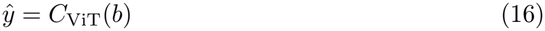

The classification confidence is:

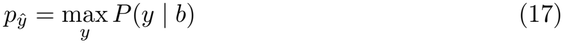

The predicted class is matched directly to its knowledge-base entry after label normalization:

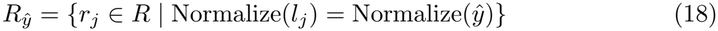

Text queries instead pass through the full pipeline above, and the top reranked entries are supplied as context. In both cases, Gemini 3.5 Flash generates the final English or Urdu response from the retrieved agronomic context. One RAG layer therefore grounds both visual and text-driven queries, through separate retrieval pathways suited to each input type.

### Algorithm 3

Two-Stage Visual Inference and RAG-Grounded Response Generation

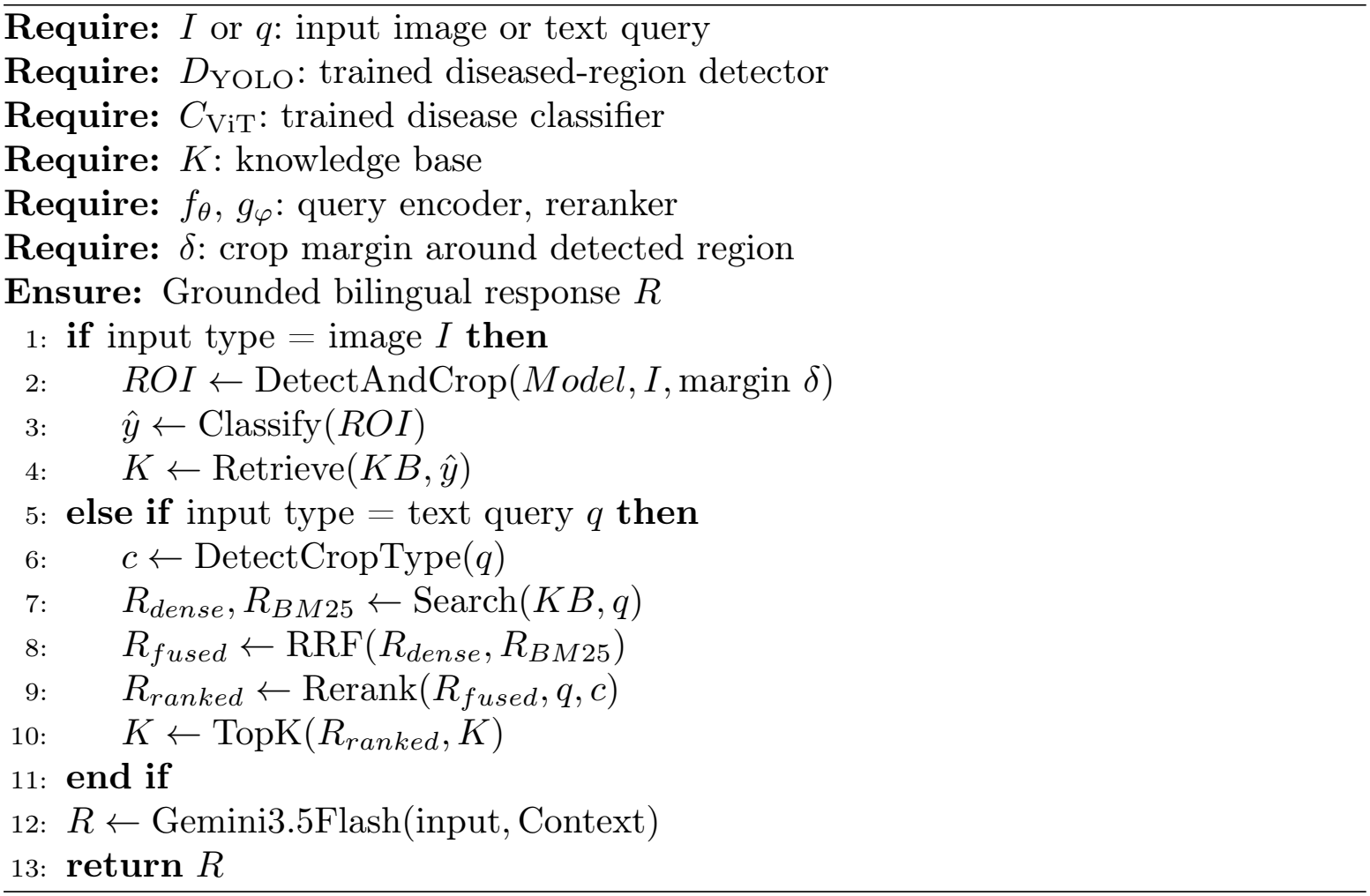

## 4 Experimental Setup

### 4.1 Evaluation Metrics

The system has three components: an image classifier, a region detector, and a retrieval-augmented knowledge base. They are assessed according to their respective tasks.

#### 4.1.1 Classification Metrics

Overall scores are calculated per class, as well as macro- and weighted-averaged F1, precision and recall. This matters because the 91 classes are imbalanced:

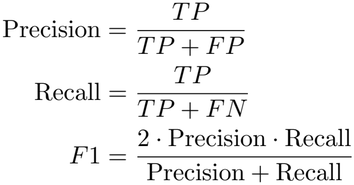

Macro-averaging weights every class equally, and weighted averaging follows the test distribution. Macro ROC-AUC (one-vs-rest) evaluates ranking quality without any threshold. A confusion matrix and calibration curve also were produced.

#### 4.1.2 Detection Metrics

Detection is scored with IoU-based box matching and Average Precision (AP):

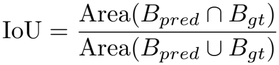

A predicted box is counted as correct when its overlap with the ground truth box (the IoU) is higher than a set threshold. We report mAP@50, which uses a threshold of 0.50, and mAP@50:95, which is the average over ten thresholds from 0.50 to 0.95 in steps of 0.05. Because the detector has only one class, mAP and AP are the same number here.

#### 4.1.3 RAG Retrieval and Generation Metrics

Retrieval is scored with Hit Rate@K for *K* ∈ {1, 3, 5, 10} . Generation quality is based on light versions of the four RAGAS dimensions: Faithfulness, Answer Relevancy, Context Precision, and Context Recall. They are reported as RAGAS-proxy scores and are computed using heuristic scorers, not the full LLM-as-judge pipeline.

### 4.2 Implementation Details

All models were trained on Kaggle using a T4 GPU with PyTorch. Model sizes and training settings are listed in Tables 4 to 6.

**Table 4.** Classifier (ViT-Base) training configuration.

| Parameter | Value |
|---|---|
| Base architecture | ViT-Base (patch size 16), ImageNet-pretrained |
| Model size | About 86M parameters; 12 layers, 12 heads, hidden size 768 |
| Hardware | Kaggle T4 GPU |
| Input resolution | 224 × 224 |
| Batch size | 32 |
| Optimizer | AdamW |
| Loss function | Focal Loss (*γ* = 2.0) + capped inverse-frequency class weights (cap = 10×) |
| Epochs | 7 completed |

**Table 5.** Detector (YOLO26s) training configuration.

| Parameter | Value |
|---|---|
| Final architecture | YOLO26s |
| Model size | About 9.5M parameters |
| Comparative architecture | YOLOv8s (earlier experimental run) |
| Hardware | Kaggle T4 GPU |
| Epochs trained | 50 |
| Batch size | 16 |
| Input resolution | 640 × 640 |
| Number of classes | 1 (“diseased”, a single generic region class) |
| Dataset split | 28,000 train / 4,085 validation / 4,085 test images |
| Crops | 14 |

**Table 6.** RAG knowledge base configuration.

| Parameter | Value |
|---|---|
| Embedding model | Multilingual E5-small (about 118M parameters, 384-dim embeddings) |
| Reranker | MiniLM-L6 cross-encoder (about 22.7M parameters, 6 layers) |
| Vector index | FAISS IndexFlatIP |
| Chunking strategy | Per-field |
| Knowledge base size | 291 entries across 14 crops |
| Regional scope | South Asia |
| Languages | English and Urdu |

## 5 Results

Table 7 shows the overall findings prior to detailed analysis. It’s not a record score. Classification, localization, bilingual retrieval and language generation are provided concurrently, on a scope of 14 crops and 91 classes, with imbalance measured and corrected. Also, the table shows where a selected single benchmark score is greater.

**Table 7.** Headline results and closest published reference points (metrics are not always directly comparable across datasets).

| Component | This work | Closest reference point |
|---|---|---|
| Integrated capa-bilities | Classification + detection + RAG + multimodal LLM in one pipeline | [7] combines all four; [22] covers detection, RAG, and an LLM |
| Language and regional ground-ing | Native English and Urdu; South Asian knowledge base (291 entries, 14 crops) | Urdu appears only in [25, 26], which use no trained vision model or RAG; [7] reports English/Chinese |
| Classification | 95.10% accuracy; 92.64% macro-F1; 0.9997 macro-AUC | Public ViT-Tiny on the same data: 90.85% (+4.25 pts); [13–16] report 98 to 99.7% on narrower class scopes |
| Detection | 69.12% mAP@50 across 14 crops (YOLOv8s baseline: 65.5%) | Field-condition detectors: 74 to 80% mAP50 [18, 19]; curated single-crop: 96 to 99% [17, 20, 21] |
| Retrieval and gen-eration | Hit@1 0.82, Hit@10 0.985; faithfulness 0.985 (RAGAS-proxy) | Hit@1 0.34, Hit@10 0.86; [23] reports 0.896 QA accuracy |

### 5.1 Classification and Detection Results

YOLO26s and ViT-Base form one two-stage pipeline, but they were trained and evaluated independently on their own held-out splits. Results are therefore reported together without one masking the other.

#### Classification Performance

We fine-tuned the final ViT-Base classifier for 7 epochs and evaluated it on the 12,414-image held-out test split. Table 8 summarizes the results.

**Table 8.** Classification results summary.

| Metric | Value |
|---|---|
| Accuracy | 0.9510 |
| Macro Precision | 0.9327 |
| Macro Recall | 0.9347 |
| Macro F1-score | 0.9264 |
| Weighted Precision | 0.9540 |
| Weighted Recall | 0.9510 |
| Weighted F1-score | 0.9513 |
| Macro AUC | 0.9997 |
| Test samples | 12,414 |
| Number of classes | 91 |
| Epochs trained | 7 |

Macro precision (93.27%), macro recall (93.47%), and macro F1 (92.64%) are all within about 2.5 points of the 95.10% accuracy.

Weighted precision, recall, and F1 are 0.9540, 0.9510, and 0.9513. These follow the class distribution of the test set and stay close to the accuracy. The macro AUC of 0.9997 shows that the model separates each class from the others very well.

The training accuracy for every epoch is shown. It increases from 82.4% in epoch 1 to 95.2% in epoch 7, following the trend of the validation accuracy (Figure 4), reaching 94.96%. The two curves stay close together, and the gains become smaller after epoch 4, so training was ended at epoch 7.

**Fig. 1.**
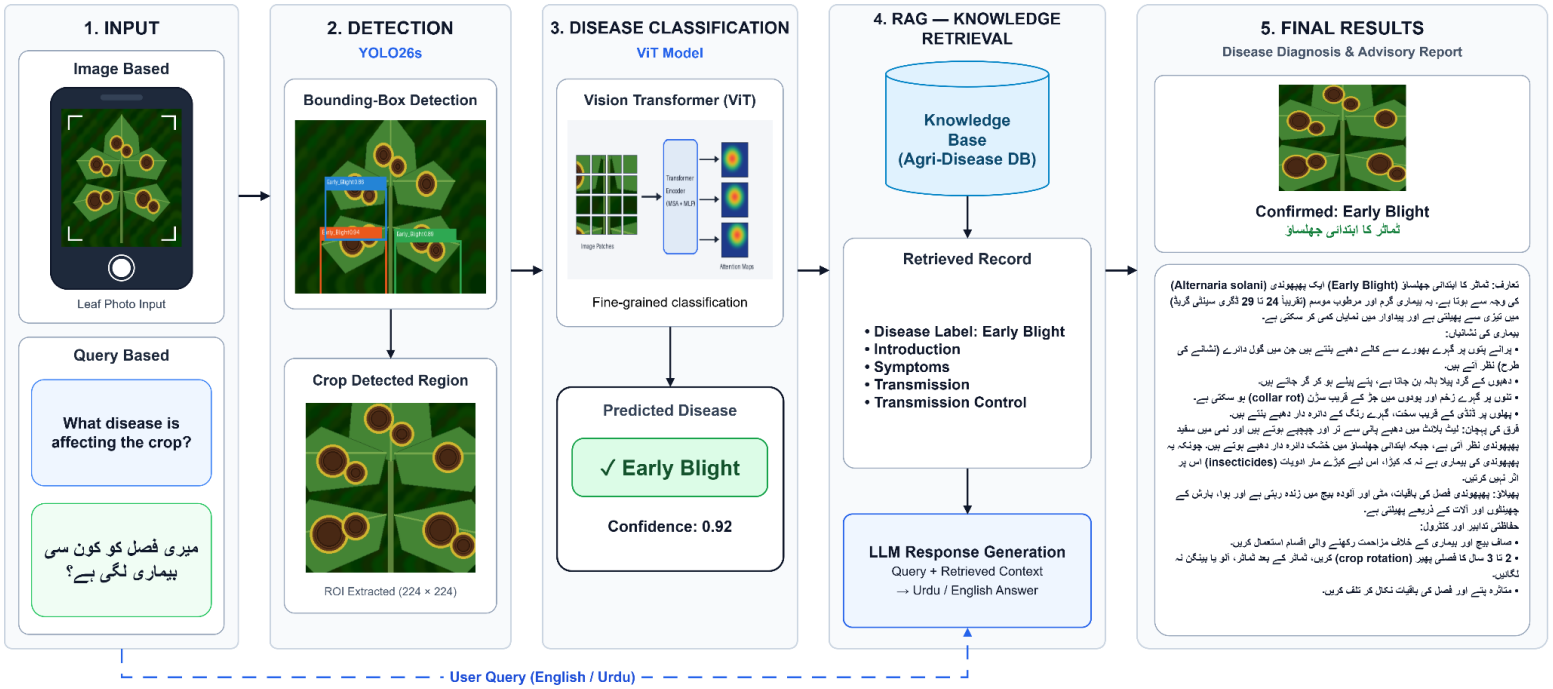
Overall architecture of the proposed framework

**Fig. 2.**
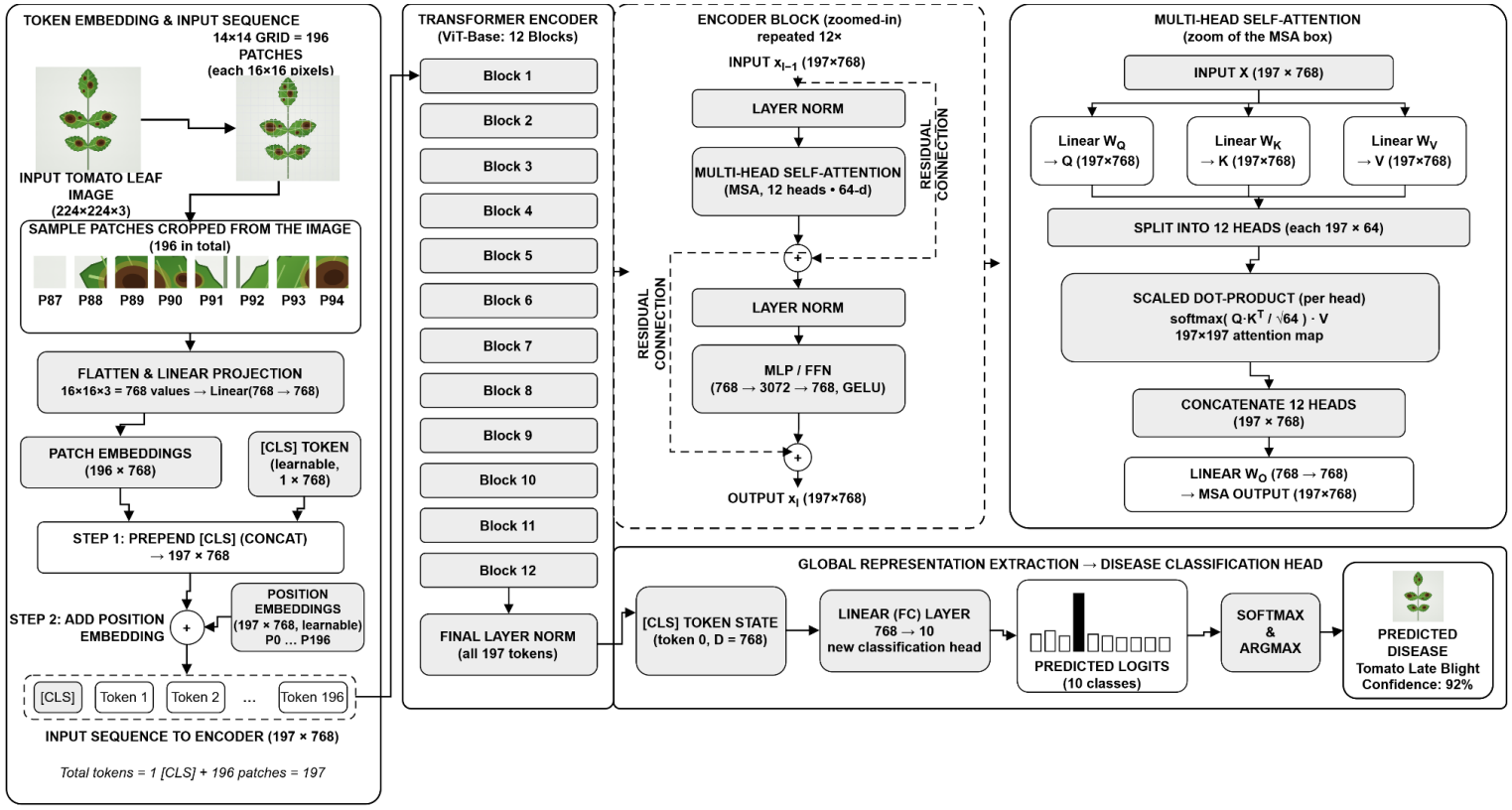
ViT-Base classification pipeline: patch embedding and tokenization, twelve-block Transformer encoder, and 91-class classification head.

**Fig. 3.**
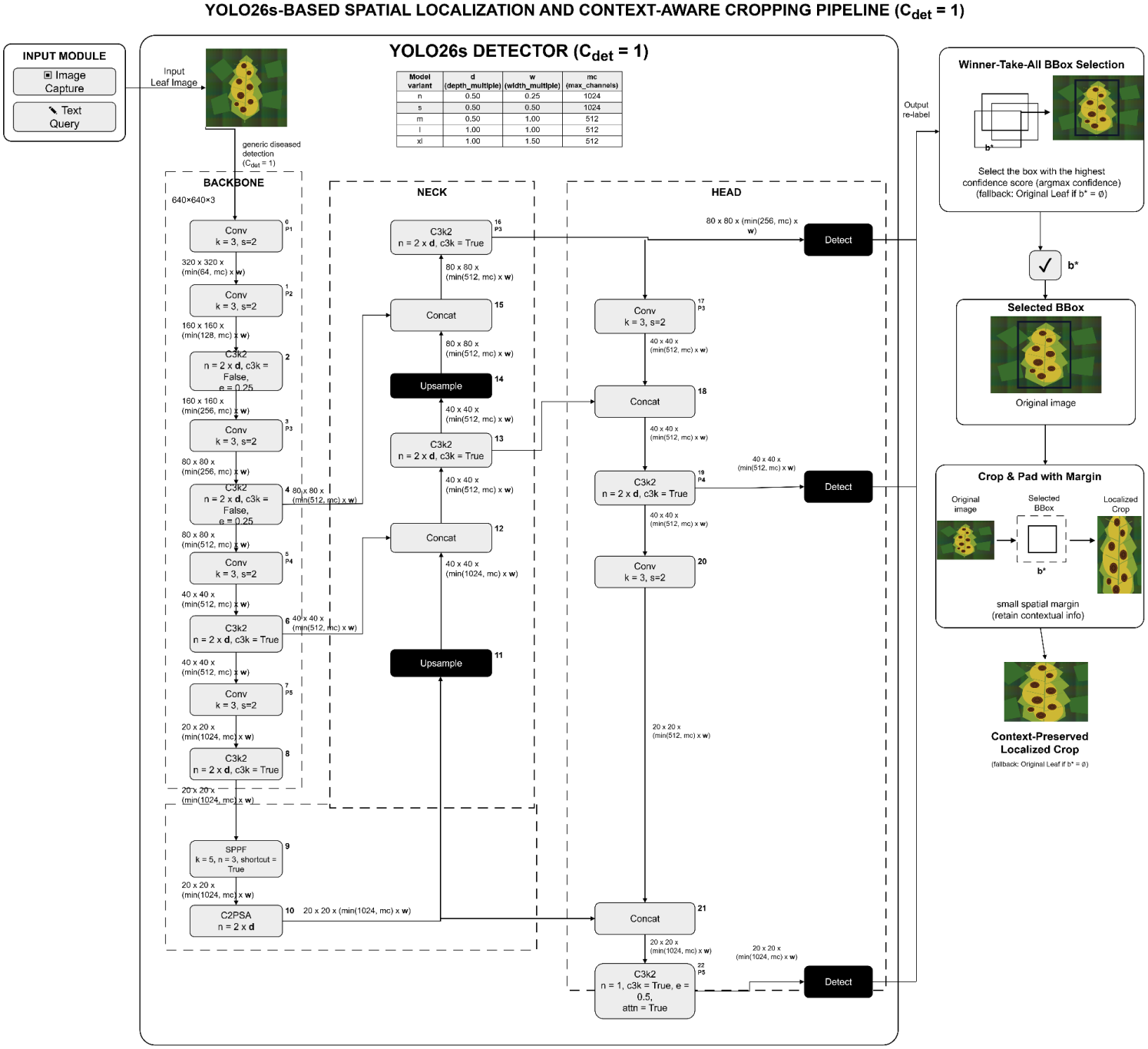
Detailed architecture and workflow of the YOLO26s-based spatial localization and context-aware cropping pipeline.

**Fig. 4.**
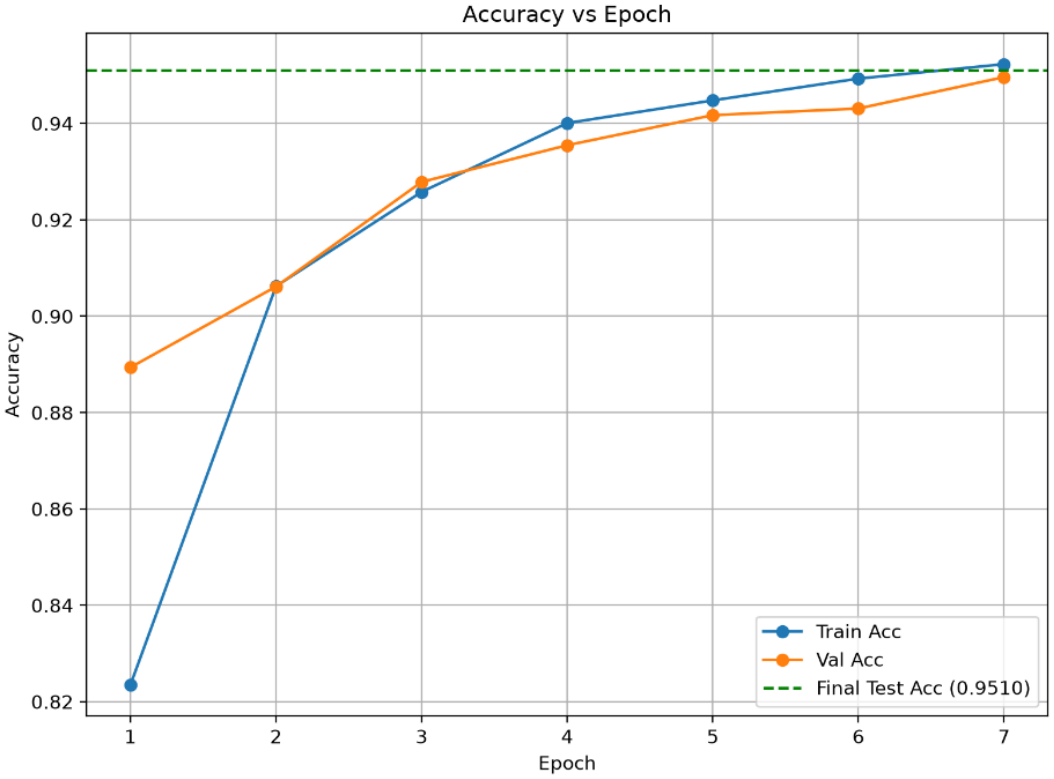
ViT-Base training and validation accuracy across seven fine-tuning epochs.

The accuracy by crop is detailed in Figure 5. All the top eight crops have more than 93% while Tea, Jute and Banana are around 80 to 81%. These crops also supply the weakest individual classes (e.g., `Banana_Crown_Rot`, several Tea sub-types, `Potato_Common_Scab`). Each of these classes has fewer than 80 training images.

**Fig. 5.**
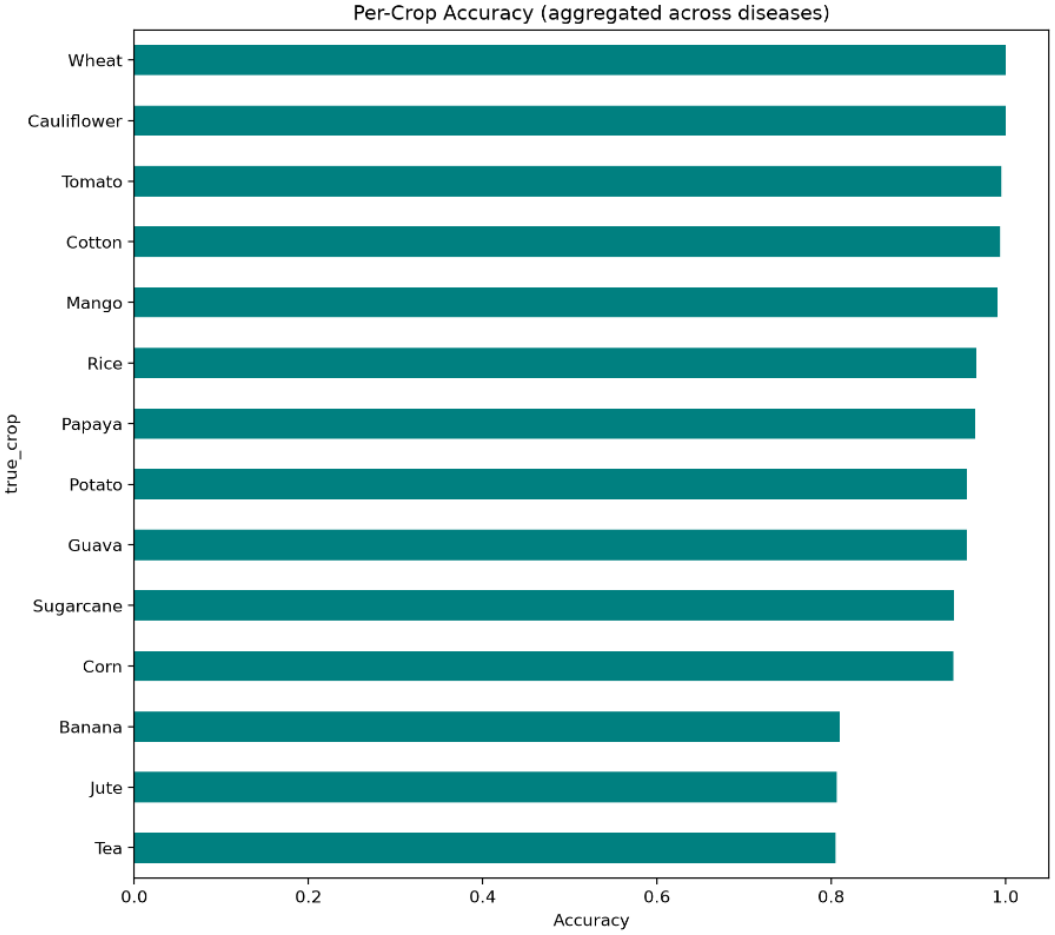
Per-crop classification accuracy, aggregated across each crop’s disease sub-classes.

#### Detection Performance

The final YOLO26s detector was trained for 50 epochs on the merged 14-crop dataset. It was evaluated on 4,085 held-out images as a single-class “diseased”-region detector. Table 9 summarizes the results.

**Table 9.** Detection results summary.

| Metric | Value |
|---|---|
| Precision | 0.7096 |
| Recall | 0.5994 |
| mAP@50 | 0.6912 |

**Table 10.** Classifier ablation: ViT-Base vs. public ViT-Tiny baseline.

| Model | Accuracy | Epochs Trained |
|---|---|---|
| ViT-Tiny | 90.85% | 3 |
| ViT-Base | 95.10% | 7 |

**Table 11.** Detector ablation: YOLOv8s vs. YOLO26s.

| Model | Precision | Recall | mAP@50 |
|---|---|---|---|
| YOLOv8s | 0.726 | 0.576 | 0.655 |
| YOLO26s | 0.7096 | 0.5994 | 0.6912 |

YOLO26s is thus a usable localizer, with precision ahead of recall. Recovering more under-detected regions is the main route to improvement. Figure 6 shows example detections on held-out images from several crops.

**Fig. 6.**
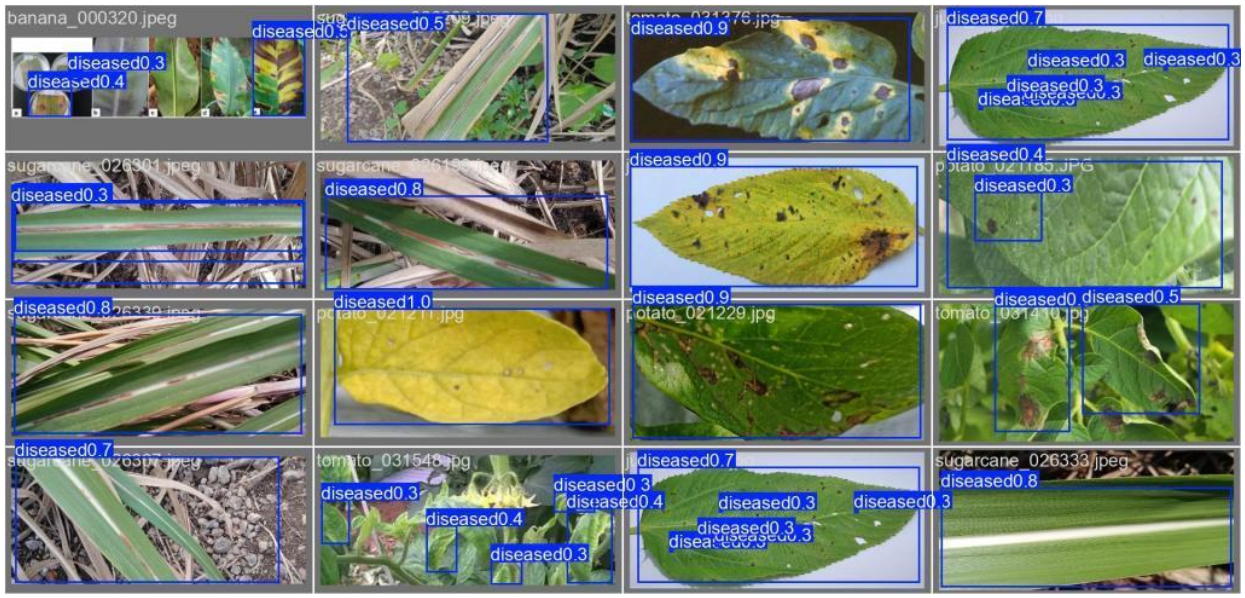
Qualitative YOLO26s detections on held-out test images across multiple crops. Boxes show predicted “diseased” regions with their confidence scores.

### 5.2 RAG Retrieval and Generation Results

The retrieval component was evaluated on queries about symptoms, transmission, control, introductions, and crop-specific information. Hit Rate@K measured retrieval, and Context Recall, Context Precision, Faithfulness, and Answer Relevancy measured generation quality.

Figure 7 shows Hit Rate@K across configurations. The baseline scores 0.34 and 0.86 (Hit@1 and Hit@10). E5 embeddings raise this to 0.39 and 0.94, and whole-entry indexing lifts Hit@1 to 0.67. The final hybrid-plus-reranker configuration reaches 0.824 and 0.985. A relevant entry now appears in the top 10 for nearly every query.

**Fig. 7.**
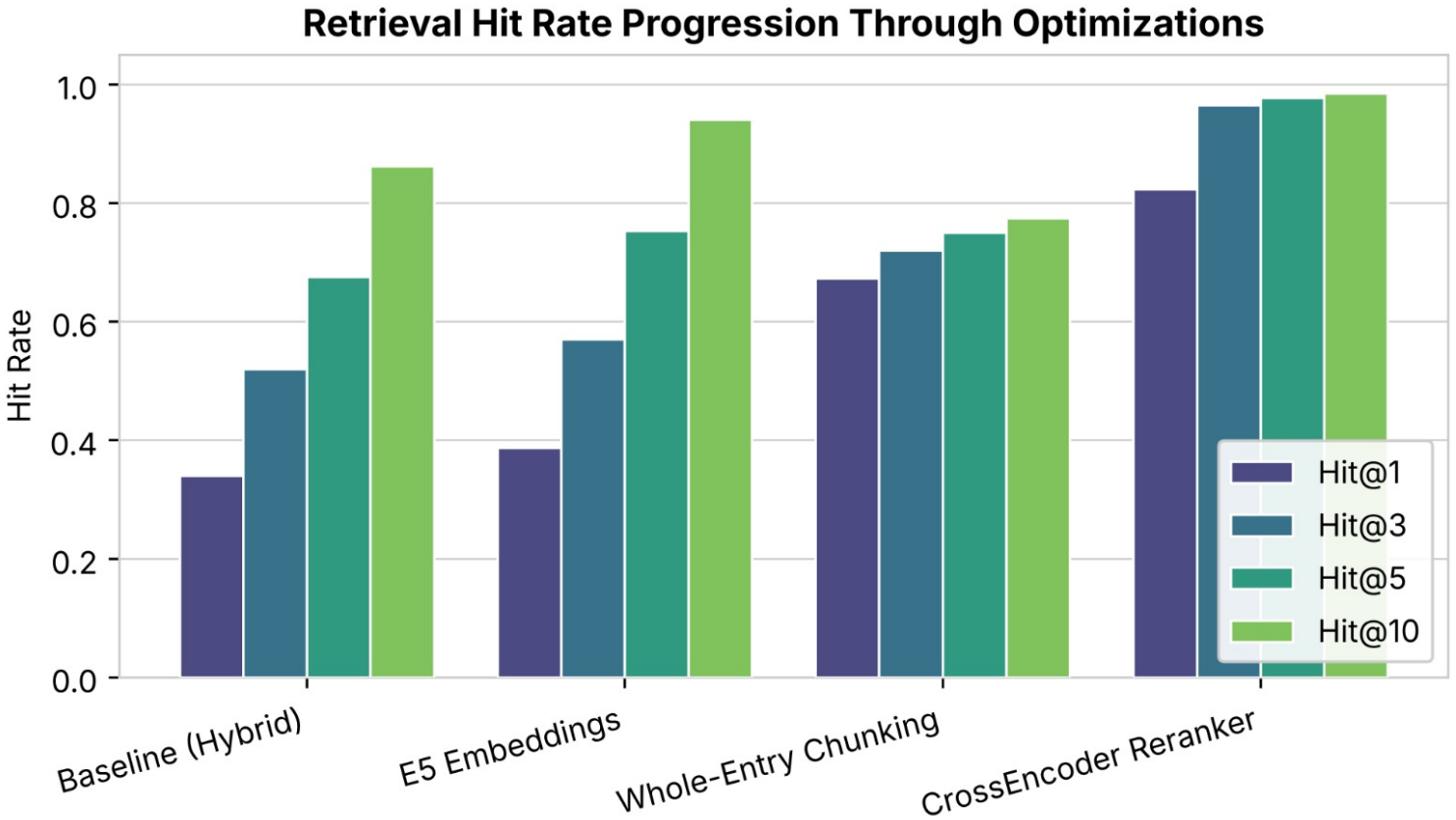
Retrieval Hit Rate@K across the successive retrieval configurations evaluated; the final, deployed configuration (CrossEncoder Reranker) reaches Hit@1 = 0.82 and Hit@10 = 0.985.

The same progression in context and generation quality are illustrated in Figure 8. Context Recall, Context Precision, Faithfulness, and Answer Relevancy rise from 0.735, 0.855, 0.950, and 0.900 at baseline to 0.980, 0.985, 0.985, and 0.965 in the final configuration. Responses are more grounded and relevant, and the context is more complete and focused.

**Fig. 8.**
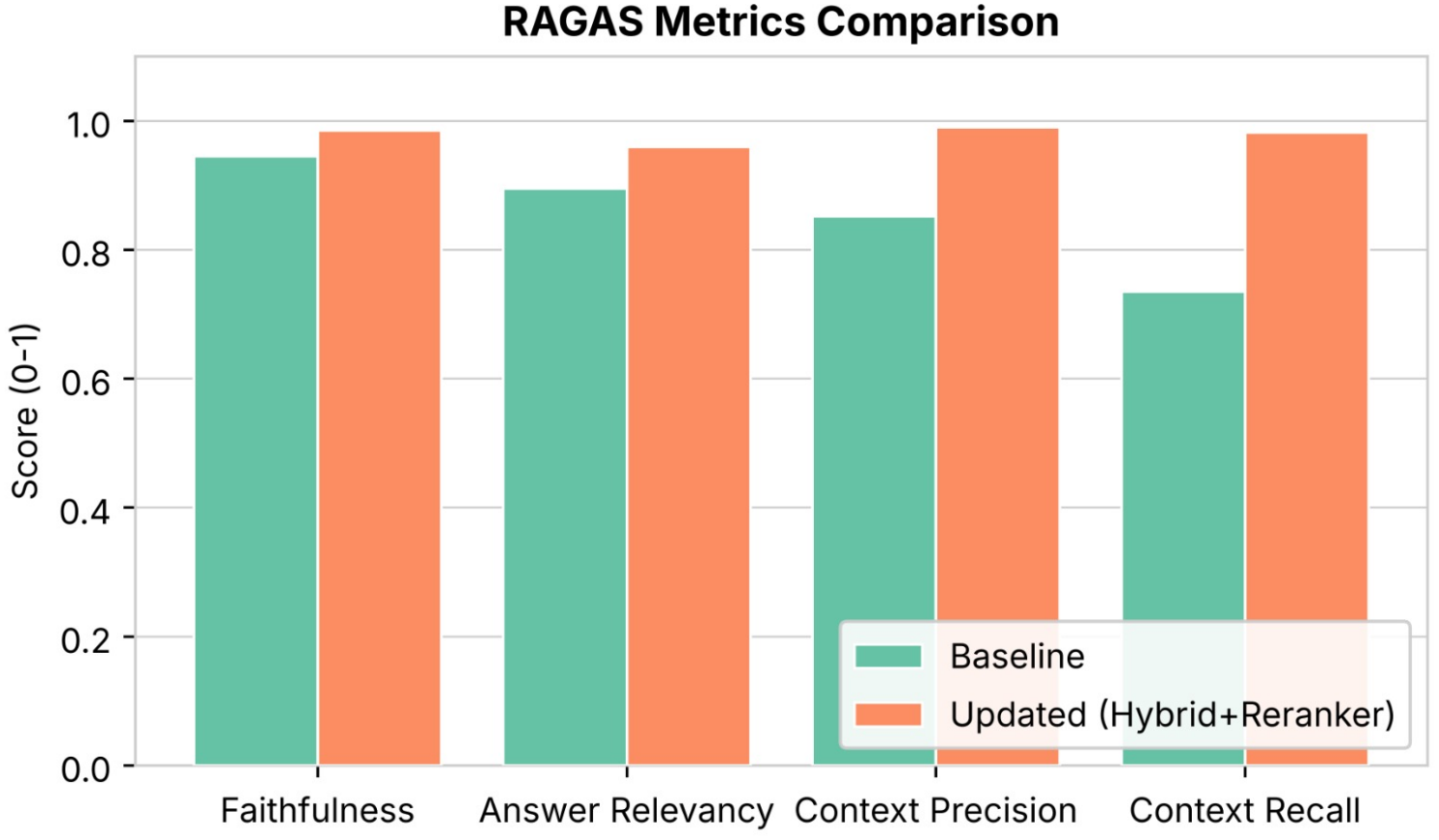
RAGAS-proxy generation metrics, baseline hybrid retrieval vs. the final hybrid-plus-reranker configuration.

The results in the final configuration are presented in Figure 9 as Hit@1 of query type. It is 0.92 for queries on symptoms, 0.88 for queries that require transmission data and 0.85 for queries that require control data, and 0.75 for queries that require introduction data.

**Fig. 9.**
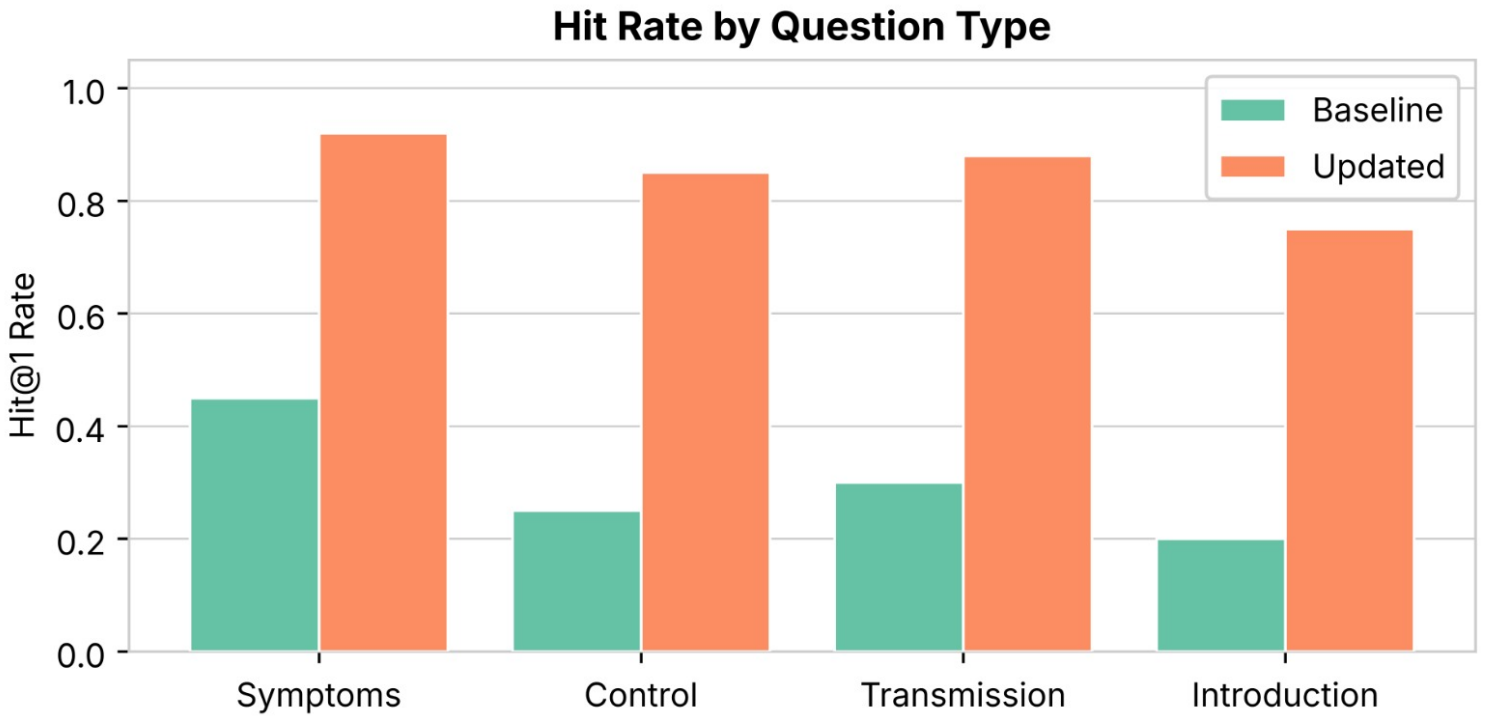
Retrieval Hit@1 rate by question type, baseline vs. updated configuration.

Every evaluated crop improved to at least 0.76 Hit@1 under the final configuration, with Rice highest overall (0.93).

Overall, retrieval and generation quality improved steadily across configurations. The final system reaches 0.82 and 0.985 Hit Rate@1 and @10, alongside high context and generation scores. This supports the retrieval-augmented approach for bilingual agricultural question answering.

## 6 Ablation and Comparative Study

This section evaluates the design choices behind the two trained visual components. It gives internal ablations against simpler configurations of the same task and compares against results reported for published multi-crop and multimodal systems.

### 6.1 Classifier: ViT-Base vs. Public ViT-Tiny Baseline

A public ViT-Tiny model fine-tuned on the same source dataset was used as a direct reference point. It was trained on the same underlying data distribution, so the comparison does not depend on a different dataset. ViT-Tiny has about 5.7M parameters, compared with about 86M for ViT-Base.

ViT-Base achieves a 4.25 percentage-point absolute accuracy gain over the public ViT-Tiny baseline. The two systems differ in more than one respect. They differ in backbone capacity, number of training epochs, and the use of capped inverse-frequency class weighting with focal loss in this work. The 4.25-point gap reflects the whole training setup, not backbone size alone. ViT-Base was trained for more epochs and used class weighting with focal loss. Both tend to help on large datasets where some classes have far fewer images than others.

### 6.2 Detector: YOLOv8s vs. YOLO26s

An initial YOLOv8s detector was trained on the same merged 14-crop detection dataset as a baseline experiment. YOLOv8s reached 0.726 precision, 0.576 recall, 0.655 mAP@50, and 0.439 mAP@50:95.

After this baseline, YOLO26s was selected as the final detector. The decision was based on the validation performance and architecture. YOLO26s is an updated, more efficient, and balanced detection design for its accuracy, computational complexity and size. This is appropriate for a pipeline where detection is followed by image classification and by knowledge retrieval. It is also small (9.5M parameters) and easy to deploy while maintaining strong localization.

The corrected detection pipeline was then used to train YOLO26s for up to 50 epochs. The final model reached 0.7096 precision, 0.5994 recall, 0.6912 mAP@50, and 0.4709 mAP@50:95.

YOLOv8s had slightly higher precision (0.726 vs. 0.7096). YOLO26s had higher recall (0.5994 vs. 0.576) and clearly better localization on both mAP measures. mAP@50 rose from 0.655 to 0.6912, and mAP@50:95 rose from 0.439 to 0.4709. YOLO26s therefore gave a better balance of precision, recall, and localization accuracy. Together with its smaller and more efficient architecture, this led to its selection as the final detector.

### 6.3 Comparison Against Published Multi-Crop and Multimodal Systems

Compared with existing approaches, the proposed framework combines fine-grained multi-crop classification, disease-region localization, and retrieval-augmented agricultural assistance in one pipeline (Table 1). Compact multi-crop classifiers [13–16] report 98 to 99.7% accuracy on 3 to 51 classes. Hybrid CNN and Transformer models [12, 16] suggest that architecture matters less than scope. This system addresses a broader taxonomy of 91 disease classes across 14 crops using 123K images. Its lower headline accuracy reflects a harder, imbalanced label space and not a weaker model. Unlike detection-focused methods [17–21], the framework performs localization and disease identification together. Its 69.12% mAP@50 is below curated single-benchmark detectors but within the range of field-condition and multi-crop detectors [18, 19]. It also covers 14 crops with one model. Multimodal and retrieval systems such as AgriDoctor [7] and [22–24] show the value of retrieval and language-based assistance. Pakistan-focused tools [25, 26] show the demand for Urdu delivery. The proposed framework combines hybrid retrieval, crop-aware knowledge grounding, and bilingual English and Urdu generation grounded in South Asian sources. This combination is absent from the reviewed literature.

## 7 Conclusion and Future Work

This work presented a multimodal crop-disease diagnosis framework. It brings disease-region detection, fine-grained classification, and a retrieval-augmented English and Urdu knowledge base into one pipeline. It addresses two gaps: class imbalance at multi-crop scale and the lack of integrated, regionally grounded advice. The imbalance-aware ViT-Base classifier reached 95.10% test accuracy and 92.64% macro-F1 across 91 classes and 14 crops. This is 4.25 percentage points higher than a public ViT-Tiny baseline on the same data. The YOLO26s detector achieved 69.12% mAP@50. The retrieval component, which uses cross-encoder reranking, returned the relevant entry in the top-10 for 98.5% of queries. Together, these results show that localization, classification, retrieval, and bilingual generation can be built, measured, and delivered as a single system rather than as separate ones.

The system has some limitations. Most classifier errors occur between visually similar disease classes of the same crop, mainly banana, such as `Banana_fungal_disease` and `Banana_Black_Pitting_or_Banana_Rust`. The weakest classes also have the fewest training images. The detector’s 69.12% mAP@50 is lower than the classifier’s accuracy, so locating diseased regions is less reliable than identifying the disease. It also uses a single “diseased” class, so it shows where a symptom is but not which disease it is, and the diagnosis depends fully on the classifier.

Future work will first address these limitations by collecting more images for the weaker classes and improving detection performance. The knowledge base will also be expanded, and language support will be extended beyond English and Urdu. The system will be validated through field trials with farmers and extension services. The models will be optimized for deployment on low-end devices. Adding context such as growth stage, weather, and location would bring the framework closer to a scalable, personalized advisory tool for agriculture.

